# Metabolic network structure shapes microbial responses to pulsed resources

**DOI:** 10.64898/2026.12.09.772505

**Authors:** Jack Jansma, Pietro Landi, Cang Hui

**Author notes:** Corresponding author, **Mailing address:** Biodiversity Informatics Unit, Department of Mathematical Sciences, Stellenbosch University, Stellenbosch 7600, South Africa.

## Abstract

The timing of resource supply can alter microbial community composition even when communities have access to the same resource pool. How these responses depend on metabolic network structure remains poorly understood. In the present study, we used a consumer–resource model of 100 bacteria and 100 metabolites to examine the joint effects of network connectivity and pulsed resource supply on community biomass and diversity as well as the performance of individual bacteria. We varied the number, temporal spacing and nominal total input of resource pulses across three resource regimes. We quantified bacterial persistence, community biomass, Shannon diversity and temporal variability using post-initialization observations. Subsequently, we used Bayesian multilevel models to relate outcomes to network position and metabolic traits. Representative trajectories suggested greater bacterial persistence at higher connectivity and resource input, whereas more frequent pulses generally reduced temporal variability of total biomass. Associations between pulse number and biomass differed among regimes and connectivity levels. Total degree and mean consumption strength were generally associated with greater bacterial biomass and more repeatable post-pulse peaks. However, these associations with network position metrics were less consistent across supply regimes. Differences among the surviving subnetworks illustrate how resource timing can filter a community within a fixed metabolic network. These results identify resource timing and metabolic traits as complementary factors in microbial community assembly. They motivate experimental tests of resource-delivery schedules and highlight the need to consider how the recipient microbiota responds to perturbation when designing microbiota-targeted interventions.

## Introduction

Microbial communities regulate carbon and nutrient cycling in soils (Wang et al., 2024), support marine food webs (Abreu et al., 2022), and contribute to host health. For example, alterations in the human gut microbiota are associated with several disorders, including depression and type 1 diabetes (Afzaal et al., 2022). Predicting how microbial communities respond to environmental change is therefore relevant to understanding ecosystem function and designing microbiota-targeted interventions. Despite experimental and theoretical progress, intervention outcomes remain difficult to predict and reproduce (Porcari et al., 2024). Mechanistic models can help close this gap by connecting environmental conditions and microbial traits to community dynamics, provided they account for the taxonomic and functional diversity of microbial communities and how their interactions vary with the environment (Koskella et al., 2017).

The majority of interactions among microbial populations are indirect and mediated via the production and consumption of metabolites. These processes can be represented as a bipartite network with bacterial populations and metabolite pools as distinct sets of nodes (Oña et al., 2025). Community dynamics then depend on microbial traits, population abundances and metabolic exchange (Ishizawa et al., 2026). A perturbation affecting one node can propagate through this network, changing community composition and function (Oña and Kost, 2022). Functional redundancy and compensatory dynamic changes in abundance can nevertheless buffer aggregate community properties (Louca et al., 2018). For example, an aquatic microbial community maintained its aggregate growth rate under increased salinity stress, despite declining diversity and a shift towards faster-growing species (Huisman et al., 2026). Furthermore, experiments in defined media show that resource supply and cross-feeding can generate reproducible community-level organization despite variation in species composition (Goldford et al., 2018). These observations distinguish compositional change from changes in community function and motivate models that resolve both population and community responses.

Resource pulses are discrete increases in resource availability, and their effects depend on their magnitude, duration, recovery rate and temporal spacing (Jentsch and White, 2019). Together with resource identity and diversity, resource pulses determine competitive and cross-feeding interactions within microbial communities (Dal Bello et al., 2021). Competition can reduce diversity when enhanced uptake by some taxa intensifies competitive exclusion (Shalev et al., 2026), whereas cross-feeding can create additional metabolic niches within a shared resource pool (Zelezniak et al., 2015). However, its overall effect depends on interaction structure and environmental conditions: metabolic exchange can promote persistence under stress, but extensive positive feedback can destabilize communities (Coyte et al., 2015; Newton et al., 2026). Resource timing may modify the effects of competition and cross-feeding. For example, a unimodal relationship between microbial diversity and resource influx frequency was observed when communities grew on cellulose as the sole carbon source, but not when they grew on glucose (Hoang et al., 2024), consistent with substrate-dependent opportunities for metabolic exchange (Cui et al., 2019). Through competition, differences among species in their nonlinear growth response to resource concentration can affect coexistence under resource fluctuations (Letten et al., 2018). Because both mechanisms depend on how and which resources arrive, and not only on how much arrives, the distinction between pulsed and continuous supply is central to interpreting microbial community experiments (Letten and Ludington, 2023).

An open question in microbial ecology is how metabolic network structure mediates the community response to resource variability. Answering this question experimentally is challenging because metabolic interactions and the components of resource pulses cannot always be manipulated independently. Surveys based on 16S rRNA gene sequencing characterize composition but cannot directly identify metabolite exchange. Furthermore, infrequent sampling can miss rapid responses to resource exposure (Schlomann and Parthasarathy, 2019; Wyss et al., 2026). Mechanistic modelling provides a link between resource use, cross-feeding and emergent community patterns (Marsland et al., 2020). Here, we use coupled ordinary differential equations (ODEs) to describe abundances of bacterial populations and metabolite concentrations in which all interactions between bacterial populations arise indirectly through the consumption and production of metabolites. Specifically, we investigate how bacterial interactions and resource pulse regimes jointly shape community dynamics and stability.

## Materials and methods

### Model construction

We adapted the coupled ODE model of Jansma et al. (2026) to describe bacterial populations and metabolites in a well-mixed environment where all populations have access to a common metabolite pool. Let *M*_i_ denote the concentration of metabolite *i* in the set ***M*** ={*M*_1_,*M*_2_,…}, and *B*_*j*_ the abundance of bacterial species *j*. Species can compete by consuming the same metabolite or cross-feed when one species consumes a metabolite produced by another (Jansma et al., 2026).

The per capita growth term for species *j,g*_*j*_ (***M***), depends on metabolite uptake and assimilation. Growth on a single limiting substrate can be described by the Monod form. We extend this form additively across metabolites:

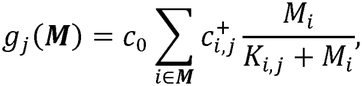

where *K*_*i,j*_ is the concentration of metabolite *i* at which uptake by species *j* reaches half its maximum. Here, *c*_0_ is an effective conversion coefficient that converts uptake into population growth. The sign of *c*_*i,j*_ determines whether species *j* consumes (*c*_*i,j*_ >0) or produces 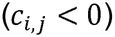 metabolite *i*. Defining 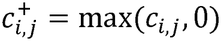 ensures that only consumed metabolites contribute directly to population growth. To reduce the number of free parameters, the maximum per capita growth rate of species *j, µ*_*max,j*_ is incorporated into 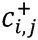, such that positive entries are effective uptake coefficients that combine uptake capacity and maximal growth on metabolite *i*. This additive formulation treats consumed metabolites as substitutable contributions to growth. The population equation (Eq. 1) combines growth with a mortality term parameterized by *d*_*j*_, with density dependence governed by *k* and a common outflow rate, *λ*. For species *j*,

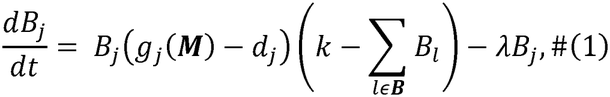

where ***B*** ={*B*_1_,*B*_2_,…} is the set of bacterial species. Provided the initial bacterial abundances are non-negative (*B*_*j*_[0] ≥ 0 for any *B*_*j*_ ∈ ***B*** ) and their sum is below *k*(i.e., Σ_*l ∈****B***_ *B*_*l*_[0] < *k)*, the simplex is forward invariant, meaning that for any community snapshot at time *t*, we have Σ_*l ∈****B***_ *B*_*l*_[*t*] < *k*.

Metabolite dynamics combine external supply, bacterial consumption and production, and removal through outflow. For metabolite *i*,

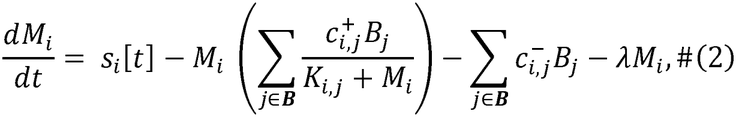

where *s*_i_[*t*] denotes the external supply rate of metabolite *i* at time *t*. Positive supply (*s*_*i*_ [*t*] > 0) adds an external resource input. Without external supply (*s*_*i*_[*t*] = 0), concentrations change only through bacterial production 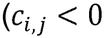, with 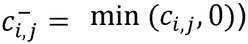 consumption 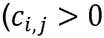, with 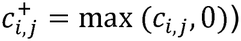 and outflow at rate *λ*. The system therefore remains open to material loss even in the absence of nutrient supply. Because 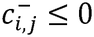, the negative of the second sum represents a non-negative production term. This means that at *M*_*i*_ = 0, we have 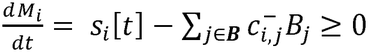 thus, bacteria can secrete a metabolite even when its initial extracellular concentration is zero, and Eq. 2 preserves non-negative metabolite concentrations. Consequently, Eqs. 1 and 2 describe indirect cross-feeding interactions within the community.

We represent external nutrient supply as a series of exponentially decaying pulses:

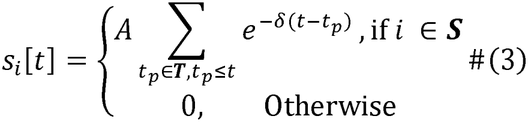

where *T* is the set of pulse times *t*_p_, and only pulses occurring at or before *t* contribute to supply. The decay rate δ determines how quickly each pulse contribution declines; larger values give shorter inputs. This describes the external supply process, whereas metabolite depletion within the community follows Eq. 2. Metabolites outside the supplied subset (*i* ∉ **S**) receive no external input (*s*_*i*_[*t*] = 0). Successive pulse contributions are additive and may overlap. The pulse amplitude *A* was scaled using the nominal input parameter *I*_total_. For a shared pulse amplitude *A*, a pulse beginning at time *τ* contributes (*A*/*δ*)[1 − exp(−*δ*(*T* − *τ*))] units of metabolite concentration by time *T*. Cumulative supply is the sum of these contributions over the pulses.

### Model implementation

We simulated a community consisting of 100 bacterial species and 100 metabolites over time interval *t* ∈ (0, *T* = 2500). Parameter values, units and their sources are listed in **Table 1**. Parameter choices define a stylized community rather than a calibration to a specific microbiota. Where possible, values were anchored to empirical scales; the mortality rate was set relative to a dilution rate used in a three-species experiment (Abreu et al., 2019), which provided a reference scale for population loss. The density scale reflects an experimentally observed total density in a three-species community (Jansma et al., 2023). The effective conversion coefficient was motivated by energy allocation theory for bacterial growth (Cylke et al., 2024).

**Table 1.** Model parameters and initial conditions.

| **Parameter/variable** | **Symbol** | **Value** | **Unit** | **Reference** |
|---|---|---|---|---|
| Mortality rate | *d<sub>j</sub>* | 0.1 | (time × billion cells mL<sup>-1</sup>)<sup>-1</sup> | Abreu et al., 2019 |
| Effective conversion coefficient | *c*<sub>0</sub> | 0.1 | a.u.<sup>-1</sup> | Cylke et al., 2024 |
| Density scale | *k* | 14 | billion cells mL<sup>-1</sup> | Jansma et al., 2023 |
| Outflow rate | *λ* | 0.01 | time<sup>-1</sup> | This study |
| Half-saturation constants | *K<sub>i,j</sub>* | LogNormal(log(0.001), 0.5) | a.u. | (Bar-Even et al., 2011) |
| Interaction coefficients | *c<sub>i,j</sub>* | Normal(0,0.1) for non-zero interactions | a.u. (billion cells mL<sup>-1</sup>)<sup>-1</sup> time<sup>-1</sup> | This study |
| Initial metabolite concentration | *M<sub>i</sub>*(0) | Uniform(10<sup>-3</sup>, 10<sup>-2</sup>) | a.u. | This study |
| Initial bacterial density | *B<sub>j</sub>*(0) | Uniform(0.05,0.2) | billion cells mL<sup>-1</sup> | This study |
| Supply rate | *s<sub>i</sub>*[*t*] | Time-dependent; set by pulse regime, number of pulses and nominal resource input. | a.u. time<sup>-1</sup> | This study |

We generated ten independent interaction matrices **C** = [*c*_*i,j*_] at each of four connectivity levels (0.15, 0.20, 0.25 and 0.30). Each potential bacteria–metabolite link was included independently with the specified probability, without imposing a minimum number of consumptive or productive links per bacterium. Non-zero coefficients *c*_*i,j*_ were sampled from `Normal`(0, 0.1), and absent links were assigned *c*_*i,j*_ = 0. A single subset of 60 of the 100 metabolites was randomly selected once to form the supplied subset **S** and was held fixed across networks, treatments and initial-condition replicates. The subset received external supply at every pulse event while the remaining 40 metabolites received no external supply but could change through bacterial consumption, production, and outflow. Half-saturation constants, *K*_*i,j*_, were drawn once and were shared across all networks, treatments and initial-condition replicates. Initial metabolite concentrations and initial bacterial densities (**Table 1**) were fully crossed with networks and treatments, pairing comparisons between pulse regimes. The stochastic pulse regime was generated with a fixed seed and was therefore identical across all runs with the same number of pulses. We treated the interaction matrix as the independent simulation unit. All random inputs were generated using fixed seeds.

The three supply regimes differed in pulse timing *t*_*p*_ (**Supplementary Figure 1A–C**) and decay rate *δ* (**Supplementary Figure 1D–F**). Each simulation included an initial pulse at *t* = 0 and all pulse times were rounded to integers. In the clustered regime (*δ* = 0.03 time^−1^), non-initial pulse times followed the exponential spacing function 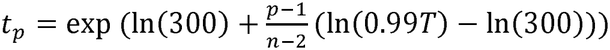, where *T* = 2500 and *n* is the total pulse count. The schedule was anchored at *t* = 300; some pulses therefore occurred after the initial phase (*t* > 500). In the stochastic regime (*δ* = 0.20 time^−1^), inter-pulse intervals were sampled from a gamma distribution (shape = 2) and rescaled so that their sum equalled *T* = 2500. The draws used a fixed seed, so for a given *n* the stochastic schedule was identical across all replicates. In the periodic regime (*δ* = 1.5 time^−1^), pulse times *t*_*p*_ were equally spaced. Because pulse timing and decay rate varied together, comparisons among regimes assess their combined effects. For each regime, we considered seven pulse counts (1, 20, 30, 40, 50, 75 and 100) and three nominal input levels (*I*_total_ = 10, 30 or 60). Changing pulse count altered the temporal distribution of supply.

The simulation design comprised 25,200 simulations: 4 connectivity levels × 3 supply regimes × 7 pulse counts × 3 nominal input levels × 10 network realizations × 10 sets of initial conditions. Each treatment combination contained ten network realizations and 100 simulated trajectories. Each trajectory described 100 bacterial populations and 100 metabolites. Simulations were performed in R [4.4.1] with the deSolve package (`version` 1.40; Soetaert et al., 2010). Pulses were not handled as explicit discontinuities. Instead, the external supply was evaluated as a time-dependent forcing term within the model equations, which were integrated with the adaptive LSODA solver (rtol = 10□□ and atol = 10□□). Solutions were recorded every 2 time units from t = 0 to 2500. In the periodic regime, pulses decay quickly (*δ* = 1.5; e-folding time 1/*δ* ≈ 0.67 time units, compared with 5 and ∼33 time units in the stochastic and clustered regimes respectively). Thus, in the periodic regime, short-lived peaks in supply, and potentially in metabolite concentrations, may fall between output times, potentially biasing peak-based metrics in the downstream analysis. We reran a stratified subset of 252 runs covering all regimes and pulse counts and recorded output every 0.05 time units. Median ratios of coarse- to fine-grid values were 98.5–100.1% for maximum, mean and time-integrated biomass, temporal biomass variability and maximum Shannon diversity. In individual periodic and stochastic runs, coarse-grid estimates of maximum total biomass were up to 20% lower than on the fine grid **(Supplementary Table 1)**. For maximum post-pulse bacterial biomass in the periodic regime, the median and 5th percentile of these ratios were 95% and 70.5%, respectively. The CV of post-pulse peaks also varied between grids, with a 95th-percentile ratio of 122.2% in the periodic regime. The denser output interval also limits the solver’s maximum step size, and this revealed a more important numerical sensitivity. In many runs total bacterial biomass fell to very low levels (∼10^−^□ ) during the resource-poor initial phase. Persistence estimates were sensitive to how the solver resolved densities below its absolute tolerance. Run-level survival classifications differed between solver settings in 34 of 168 periodic and stochastic runs and agreed in all 84 clustered runs **(Supplementary Table 2)**. The reported rank trends in community biomass agreed in direction across settings. Mean and time-integrated biomass increased with pulse number in the periodic and stochastic regimes (Spearman’s ρ = 0.94 vs. 0.89 and 0.83 vs. 0.83, respectively), and maximum biomass decreased in the clustered regime (ρ =−0.94 in both settings).

### Network properties and outcomes

To avoid including the initial transient dynamics (*t* < 500) associated with the initialization, the analysis used recorded times *t* from 500 to 2500. This window represents post-initialization dynamics and may include nonstationary behaviour. Community biomass metrics and the maximum Shannon diversity are defined in **Table 2**. Shannon diversity was calculated from the relative abundances of bacteria satisfying *B* > 10^−6^. Lower biomass coefficients of variation (CVs) indicate smaller relative fluctuations. They do not measure recovery rate, resistance or resilience. These dimensions of ecological stability can respond differently to perturbation (Arnoldi et al., 2016).

**Table 2.**
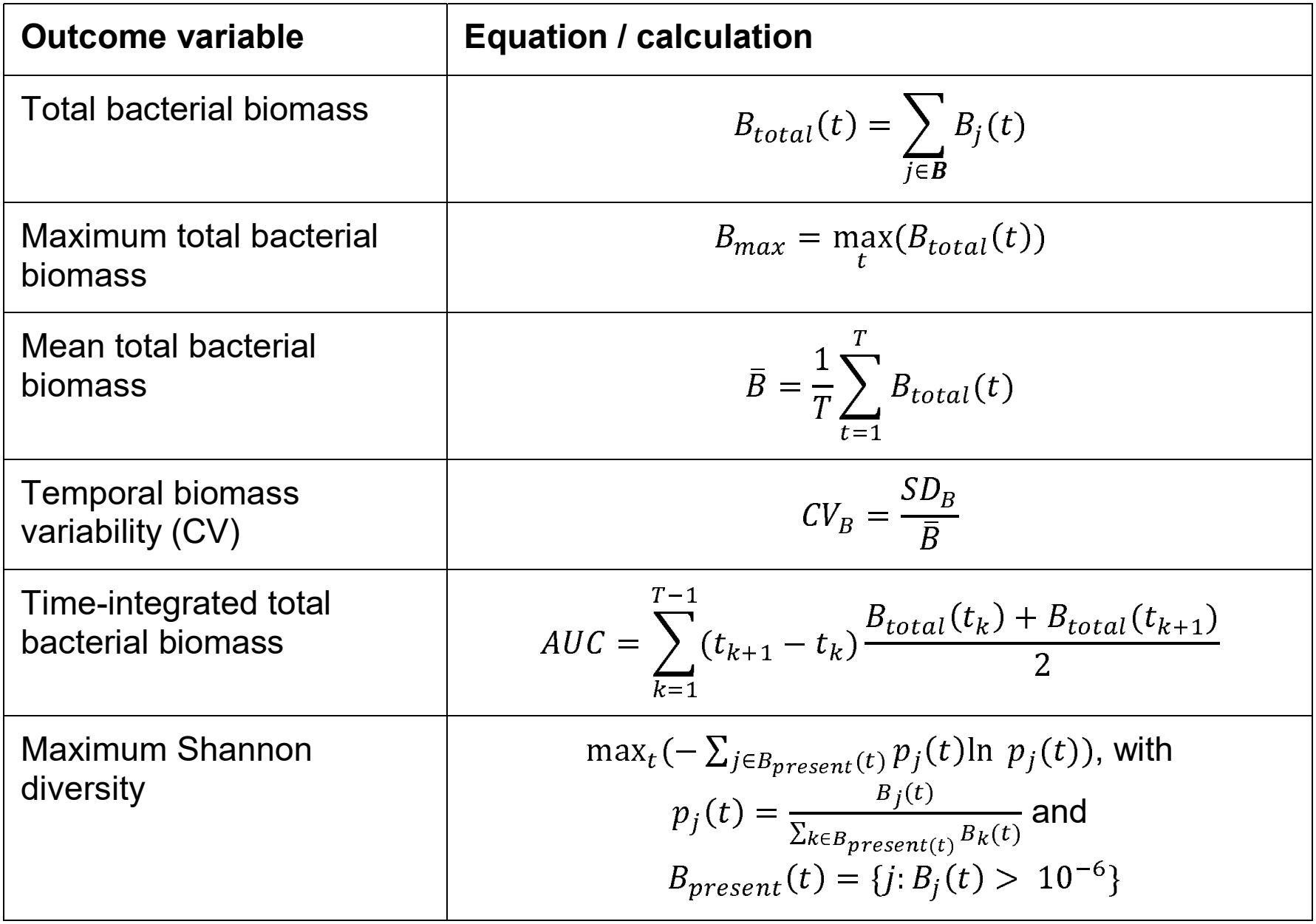
Community biomass and diversity outcomes.

| **Outcome variable** | **Equation / calculation** |
|---|---|
| Total bacterial biomass | $B_{total}(t) = \sum_{j \in \boldsymbol{B}} B_j(t)$ |
| Maximum total bacterial biomass | $B_{max} = \max_{t}(B_{total}(t))$ |
| Mean total bacterial biomass | $\bar{B} = \frac{1}{T} \sum_{t=1}^{T} B_{total}(t)$ |
| Temporal biomass variability (CV) | $CV_B = \frac{SD_B}{\bar{B}}$ |
| Time-integrated total bacterial biomass | $AUC = \sum_{k=1}^{T-1} (t_{k+1} - t_k) \frac{B_{total}(t_k) + B_{total}(t_{k+1})}{2}$ |
| Maximum Shannon diversity | $\max_t(-\sum_{j \in B_{present}(t)} p_j(t) \ln p_j(t))$, with $p_j(t) = \frac{B_j(t)}{\sum_{k \in B_{present(t)}} B_k(t)}$ and $B_{present}(t) = \{j: B_j(t) > 10^{-6}\}$ |

Bacterial properties **(Table 3)** were calculated from each generated interaction matrix **C** or from its undirected projection onto bacterial nodes. To obtain the unipartite projection, we first converted **C** to a binary incidence matrix **C**^bin^ ∈ {0,1}^*M*×*B*^:

**Table 3.**
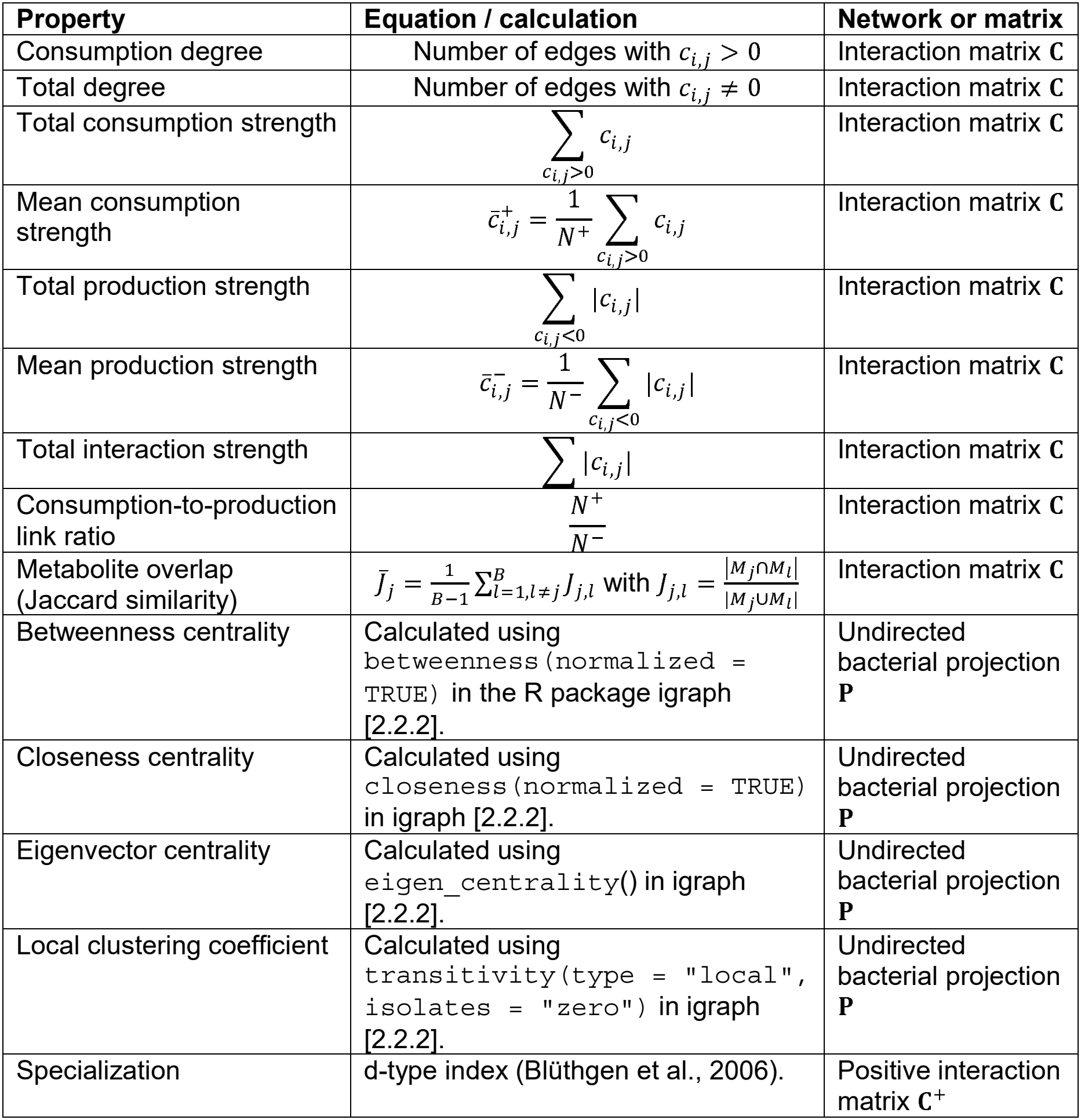
Bacterial metabolic and network properties.

| **Property** | **Equation / calculation** | **Network or matrix** |
|---|---|---|
| Consumption degree | Number of edges with *c*<sub>*i,j*</sub> > 0 | Interaction matrix **C** |
| Total degree | Number of edges with *c*<sub>*i,j*</sub> ≠ 0 | Interaction matrix **C** |
| Total consumption strength | $\sum_{c_{i,j}>0} c_{i,j}$ | Interaction matrix **C** |
| Mean consumption strength | $\bar{c}_{i,j}^{+} = \frac{1}{N^{+}} \sum_{c_{i,j}>0} c_{i,j}$ | Interaction matrix **C** |
| Total production strength | $\sum_{c_{i,j}<0} \|c_{i,j}\|$ | Interaction matrix **C** |
| Mean production strength | $\bar{c}_{i,j}^{-} = \frac{1}{N^{-}} \sum_{c_{i,j}<0} \|c_{i,j}\|$ | Interaction matrix **C** |
| Total interaction strength | $\sum \|c_{i,j}\|$ | Interaction matrix **C** |
| Consumption-to-production link ratio | $\frac{N^{+}}{N^{-}}$ | Interaction matrix **C** |
| Metabolite overlap (Jaccard similarity) | $\bar{J}_{j} = \frac{1}{B-1} \sum_{l=1,l \neq j}^{B} J_{j,l}$ with $J_{j,l} = \frac{\|M_{j} \cap M_{l}\|}{\|M_{j} \cup M_{l}\|}$ | Interaction matrix **C** |
| Betweenness centrality | Calculated using betweenness(normalized = TRUE) in the R package igraph [2.2.2]. | Undirected bacterial projection **P** |
| Closeness centrality | Calculated using closeness(normalized = TRUE) in igraph [2.2.2]. | Undirected bacterial projection **P** |
| Eigenvector centrality | Calculated using eigen_centrality() in igraph [2.2.2]. | Undirected bacterial projection **P** |
| Local clustering coefficient | Calculated using transitivity(type = "local", isolates = "zero") in igraph [2.2.2]. | Undirected bacterial projection **P** |
| Specialization | d-type index (Blüthgen et al., 2006). | Positive interaction matrix **C**<sup>+</sup> |

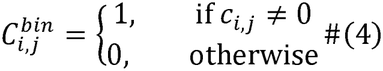

where *M* and *B* are the numbers of metabolites and bacterial species, respectively. 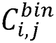 describes the presence or absence of a link between metabolite *i* and bacterium *j*. The projection is **P** = (**C**^bin^)^T^**C**^bin^, with 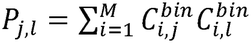. Thus, *P*_*j,l*_ counts the metabolites shared by bacterium *j* and bacterium *l*. We removed self-links (*P*_*j,j*_ = 0) and defined an edge wherever *P*_*j,l*_ > 0. An edge therefore denotes a shared metabolite association, irrespective of whether each bacterium consumes or produces that metabolite. It does not by itself establish a competitive or cross-feeding interaction.

Bacterial outcomes were calculated from post-transient observations *t* within the analysis window [500,2500] (**Table 4**). Post-pulse peak biomass was measured within a regime-specific window, *W*_*r*_, starting at the first output time after each pulse and spanning 25, 5 and 10 output time steps (50, 10 and 20 time units) for the clustered, periodic and stochastic regimes, respectively. Window lengths were chosen to reflect the regime-specific pulse decay rates, δ, with the aim of capturing the main biomass response. Windows ended before the next pulse or at the end of the simulation. Because window length differed among regimes, *r*, we primarily compared peak-based outcomes within regimes.

**Table 4.** Bacterial outcome variables.

| **Outcome variable** | **Equation / calculation** |
|---|---|
| Mean biomass | $\overline{B_j} = \frac{1}{T}\sum_{t=1}^{T} B_j(t)$ |
| Maximum post-pulse biomass | $B_j^{max} = \max_{p \in P} h_{j,p}$ with $h_{j,p} = \max_{t \in W_r} B_j(t)$ |
| Variability of post-pulse peaks (CV) | $CV_{p,j} = \frac{\mathrm{SD}_{p \in P}(h_{j,p})}{\mathrm{mean}_{p \in P}(h_{j,p})}$ |
| Temporal biomass variability (CV) | $CV_j = \frac{\mathrm{SD}(B_j(t))}{\mathrm{mean}(B_j(t))}$ |

#### Bayesian modelling

We fitted Bayesian multilevel regression models to relate bacterial properties to each of four outcomes, separately within each supply regime. Two predictor groups (*K* _g_ for *g* ∈ {*position, traits*}) were analyzed separately: network position *K*_*position*_ = {specialization, betweenness and eigenvector centrality} and metabolic traits *K*_*traits*_ = (total degree, mean consumption strength and mean production strength). Predictors were selected to reduce collinearity (**Supplementary Figure 2**) and were standardized. Outcomes were square-root transformed to reduce right skew. Let *y*_*j,s,p*_ denote the outcome of bacterium *j* in network *s* under pulse treatment *p* (the number of pulses). We regressed the square-root-transformed outcome on the standardized predictor 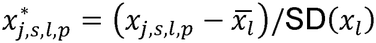, where 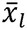 and SD(*x*_*l*_) are the mean and standard deviation of predictor *l*, respectively. The model was fitted separately for each pulse regime and included a network-level random intercept, and pulse-count-specific intercepts and slopes:

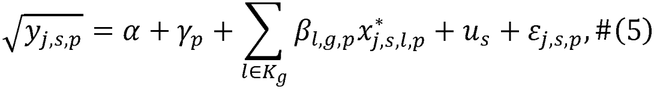

Here, *α* is the population-level intercept for the reference treatment of 20 pulses, and *γ*_*p*_ is the intercept contrast between pulse treatment *p* and the reference treatment (*γ*_20_ = 0). The term *u*_*s*_ is the network-level random intercept, and *ε*_*j,s,p*_ is the residual. We allowed residual standard deviation to vary among pulse treatments, with 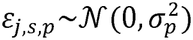 and log(*σ*_*p*_) = *ζ*_*p*_, following evidence of heteroscedasticity in preliminary posterior predictive checks.

Each slope *β*_*l,g,p*_ estimates a partial association conditional on the other predictors in group *g* at pulse treatment *p*. These are adjusted associations, rather than causal effects, and models for one predictor group do not adjust for predictors in the other group. Priors were specified as follows:

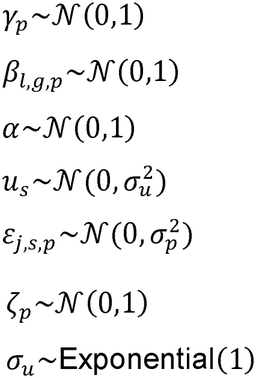

Models were fitted using Hamiltonian Monte Carlo with the No-U-Turn Sampler in `brms` version 2.22.0 and the `cmdstanr` backend. Each model used four chains of 4,000 iterations, including 2,000 warm-up iterations per chain, giving 8,000 retained posterior draws in total. We set `adapt_delta` to 0.95 and the maximum tree depth to 12.

Bacteria were included if their abundance exceeded 10 □ □ in more than 5% of post-transient observations. A model was not fitted if its data, pooled across pulse numbers, contained fewer than 20 observations, came from fewer than two networks, or covered fewer than two pulse numbers. We assessed convergence and sampling efficiency for the population-level coefficients, the residual and network-level standard deviations. The diagnostic criteria were 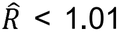, bulk and tail effective sample sizes (*N*_eff_ ) > 400, and no divergent transitions. Departures from these criteria are reported below and limit inference from the affected models.

## Results

### Network connectivity and resource supply shape observed persistence and community biomass

Representative bacterial trajectories illustrate differences in persistence among connectivity and nominal nutrient input levels. At medium resource input, communities with connectivity 0.30 retained more bacteria above the abundance threshold than those with connectivity 0.15 **(Supplementary Figure 3A–C)**. At connectivity 0.25, higher nominal input similarly appeared to support greater persistence **(Supplementary Figure 3D–F)**. In these examples, persistence was generally greatest under clustered supply, followed by periodic and stochastic supply. The trajectories illustrate possible responses to differences in regime, connectivity and input. Some bacteria fell below the abundance threshold and remained there. Bacteria with *B* >10^−6^ were treated as present. Subsequent community analyses focused on connectivity levels 0.25 and 0.30 after excluding the transient phase (*t*`<500` ).

For each network, community outcomes **(Table 2)** were averaged across its ten sets of initial conditions **(Figure 1)**. Higher nominal input generally increased maximum, mean and time-integrated biomass. The relationship with pulse count depended on connectivity and supply regime. At connectivity 0.25, maximum biomass peaked at lower pulse counts in the clustered regime **(Figure 1A)**, intermediate counts in the periodic regime **(Figure 1B)** and higher counts in the stochastic regime **(Figure 1C)**. At connectivity 0.30, maximum biomass in the periodic regime was highest at the lowest plotted pulse count. In the stochastic regime, maximum biomass increased more gradually with pulse count. Mean and time-integrated biomass also varied among regimes. Because the integration window was fixed, these two outcomes describe closely related aspects of standing biomass. Maximum Shannon diversity broadly followed the biomass patterns, but differences among input levels were less pronounced, except for the reduced diversity at high pulse counts under low input in the clustered regime. Temporal variability of total biomass generally declined as pulse count increased, with comparatively little separation among input levels. Variation among network-level summaries also declined. These descriptive patterns are consistent with more sustained resource availability under frequent supply, but do not identify which component of each regime caused the response.

**Figure 1.**
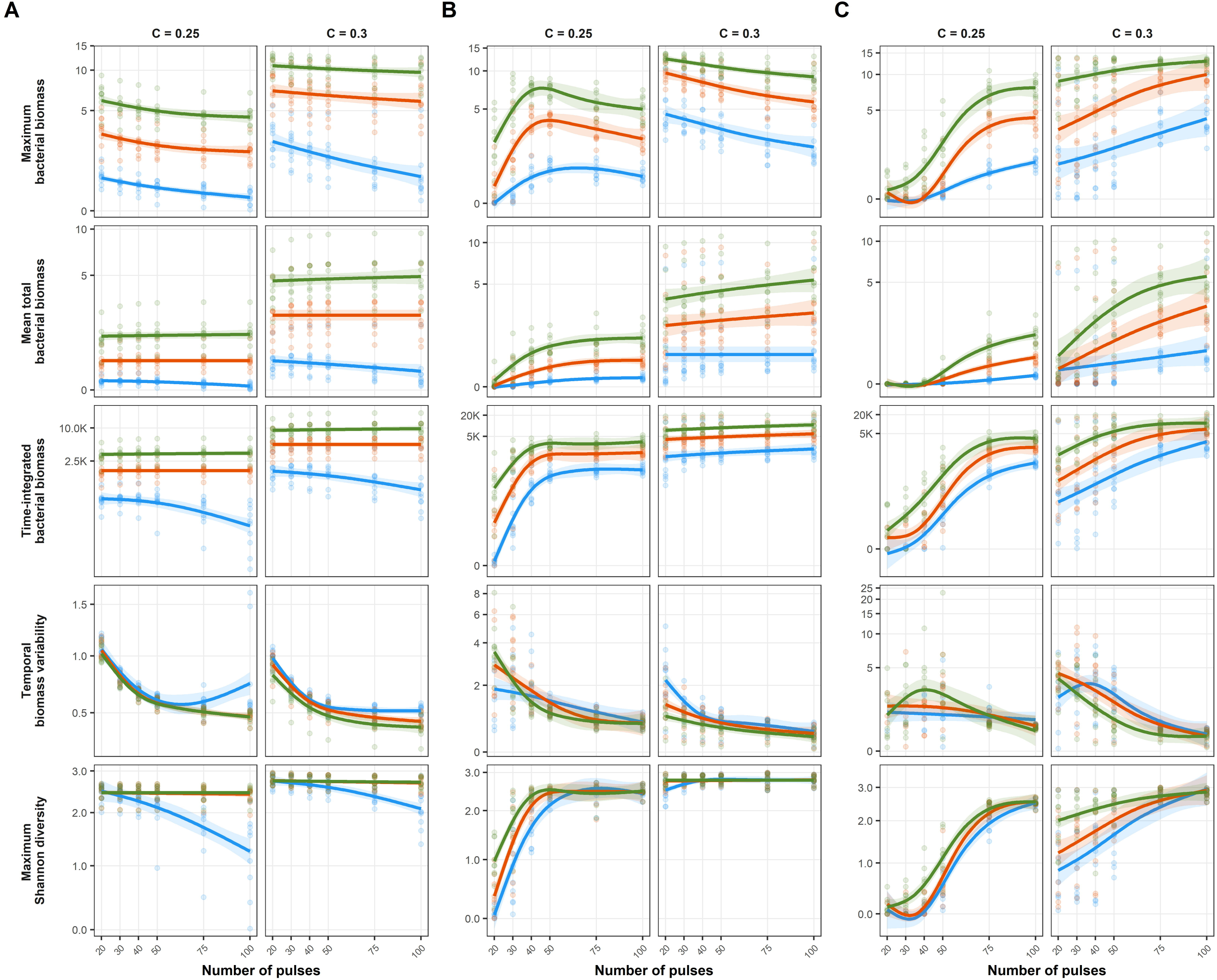
Community biomass, diversity and temporal variability across resource pulse regimes. Effects of pulse count on community outcomes under (A) clustered, (B) periodic and (C) stochastic resource supply. Within each panel, columns show network connectivity (C = 0.25 or 0.30); rows show maximum total biomass, mean total biomass, time-integrated total biomass, the coefficient of variation (CV) of total biomass, and maximum Shannon diversity. Outcomes were calculated after excluding the initial transient phase (t < 500). The axis labelled “Temporal biomass variability” shows the coefficient of variation, with lower values indicating less temporal variability. Green, orange and blue indicate nominal resource inputs of 60, 30 and 10, respectively. Each point represents one interaction network, averaged across ten sets of initial conditions. Generalized additive models were fitted separately for each input level using cubic regression splines (basis = “cs”, *k* = 4); shaded bands show 95% confidence intervals for the fitted smooths. The y-axes use pseudo-logarithmic scales. The single-pulse treatment was excluded because most bacterial populations fell below the extinction threshold during the transient phase.

### Surviving bacterial subnetworks vary with pulse regime and count

The observed variation in community responses across pulse regimes and number of resource pulses suggests that bacterial responses may depend on network topology and individual metabolic traits. We visualized networks at connectivity 0.25 and nominal input 60, where more bacteria persisted than under lower input **(Supplementary Figure 3**). Representative networks differed among pulse regimes and counts **(Figure 2)**. In the clustered regime, the displayed subnetworks were similar between 20 and 30 pulses and among 40, 50, 75 and 100 pulses. The periodic and stochastic examples showed more gradual differences across pulse counts. These visualizations retain the surviving bacteria and their linked metabolites from the prescribed network. They therefore illustrate changes in community membership and abundance, rather than changes to the underlying interaction coefficients. A single representative simulation cannot establish distinct stable states or their prevalence across replicates.

**Figure 2.**
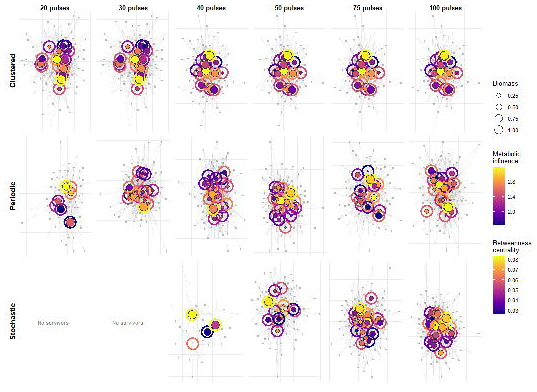
Surviving bacterial communities across resource pulse regimes and pulse counts. Representative bacteria–metabolite networks with connectivity C = 0.25 and nominal resource input 60. For each panel, the post-transient pulse whose response window lies closest to t = 2000 was selected. Rows show pulse regimes and columns show pulse counts. Circles represent bacteria and squares represent metabolites. Only bacteria with final biomass above the operational extinction threshold (10^−^□ ) are shown, together with metabolites linked to at least one surviving bacterium. Bacterial node size is proportional to the square root of mean peak biomass. Node fill shows betweenness centrality, recalculated for each panel on the displayed unweighted, undirected bipartite network. The outer ring shows metabolic influence, the bacterium’s total absolute interaction strength ∑_i_ |*c*_i,j_| over all metabolites. Layouts (Fruchterman–Reingold) were computed separately for each panel. “No survivors” indicates that no bacterium met the display criterion.

### Associations with network position depend on the resource regime

We related bacterial biomass outcomes to network centrality, clustering and metabolic specialization **(Table 3)**. In the clustered regime **(Supplementary Figure 4A)**, mean and maximum bacterial biomass tended to decrease with betweenness centrality and specialization and to increase weakly with clustering, closeness and eigenvector centrality. Associations with temporal variability were generally weak. Greater specialization was associated with higher post-pulse peak variability. The periodic regime **(Supplementary Figure 4B)** showed broadly similar associations with mean biomass, although peak outcomes and variability differed among pulse counts. Some peak responses were greater at intermediate pulse counts than under more frequent supply. The stochastic regime **(Supplementary Figure 4C)** showed less consistent associations between positional properties and outcomes. Temporal biomass variability tended to be greater at lower pulse counts, although associations with positional metrics varied among regimes and counts. Maximum post-pulse biomass varied nonmonotonically with pulse count in some cases. These exploratory differences may partly reflect changes in persistence and in the number and timing of peaks included in each metric.

### Consumption traits show consistent associations with bacterial biomass

The weak and inconsistent relationships observed in the stochastic regime suggest that network position alone is insufficient to explain bacterial responses under highly irregular resource inputs. We therefore examined whether the strength of metabolite uptake was more consistently associated with bacterial performance. Metabolic traits showed more consistent descriptive associations with biomass than network position. In the clustered regime **(Supplementary Figure 5A)**, greater total degree and total consumption strength were associated with higher mean and maximum post-pulse biomass and less variation among post-pulse peaks. Total production strength showed little association with biomass. Similar patterns occurred in the periodic regime **(Supplementary Figure 5B)**, with clearer separation among pulse counts. Total consumption strength remained positively associated with biomass among surviving bacteria in the stochastic regime **(Supplementary Figure 5C)**, although the relationship was weaker at lower pulse counts, where fewer bacteria persisted.

### Bayesian models estimate adjusted associations and reveal limits to model fit

To estimate how associations between bacterial properties and outcomes varied with pulse count **(Supplementary Figures 4 and 5)**, we fitted 24 Bayesian multilevel models: two predictor groups × four outcomes × three supply regimes. Pulse count entered as a categorical predictor with treatment-specific slopes and residual standard deviations. Each network had a random intercept. Slopes therefore describe associations adjusted for other predictors within the same group. In 23 of the 24 models, all reported 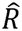 values were below 1.01; five parameters in the remaining model were between 1.01 and 1.012 **(Supplementary Figure 6A)**. Bulk and tail effective sample sizes exceeded 600 for all reported parameters **(Supplementary Figure 6B**,**C)**. Six models had post-warm-up divergences, with 11 divergences among 192,000 retained draws and at most three per model. All affected models belonged to the network-position group but were not limited to a single pulse regime or outcome variable. The posterior summaries from models with sampling warnings warrant cautious interpretation.

Posterior predictive checks used 200 replicated datasets per model. Observed means and SDs for pulse-count groups fell within the corresponding 95% posterior predictive intervals in 281 of 288 comparisons (97.6%, **Supplementary Figures 7 and 8**). Six of the seven exceptions occurred in the periodic regime. These checks assess agreement for selected summaries of the fitted data. Replicated distributions reproduced the main patterns in mean biomass and maximum post-pulse biomass for both the bacterial traits **(Figure 3A)** and the network position **(Figure 3B)**. In the clustered and stochastic regimes, the observed distributions of temporal biomass variability and variability among post-pulse peaks had a secondary mode that the models missed. Its origin remains unresolved. Slopes for these outcomes summarize linear associations on the square-root scale and do not capture the full distribution structure.

**Figure 3.**
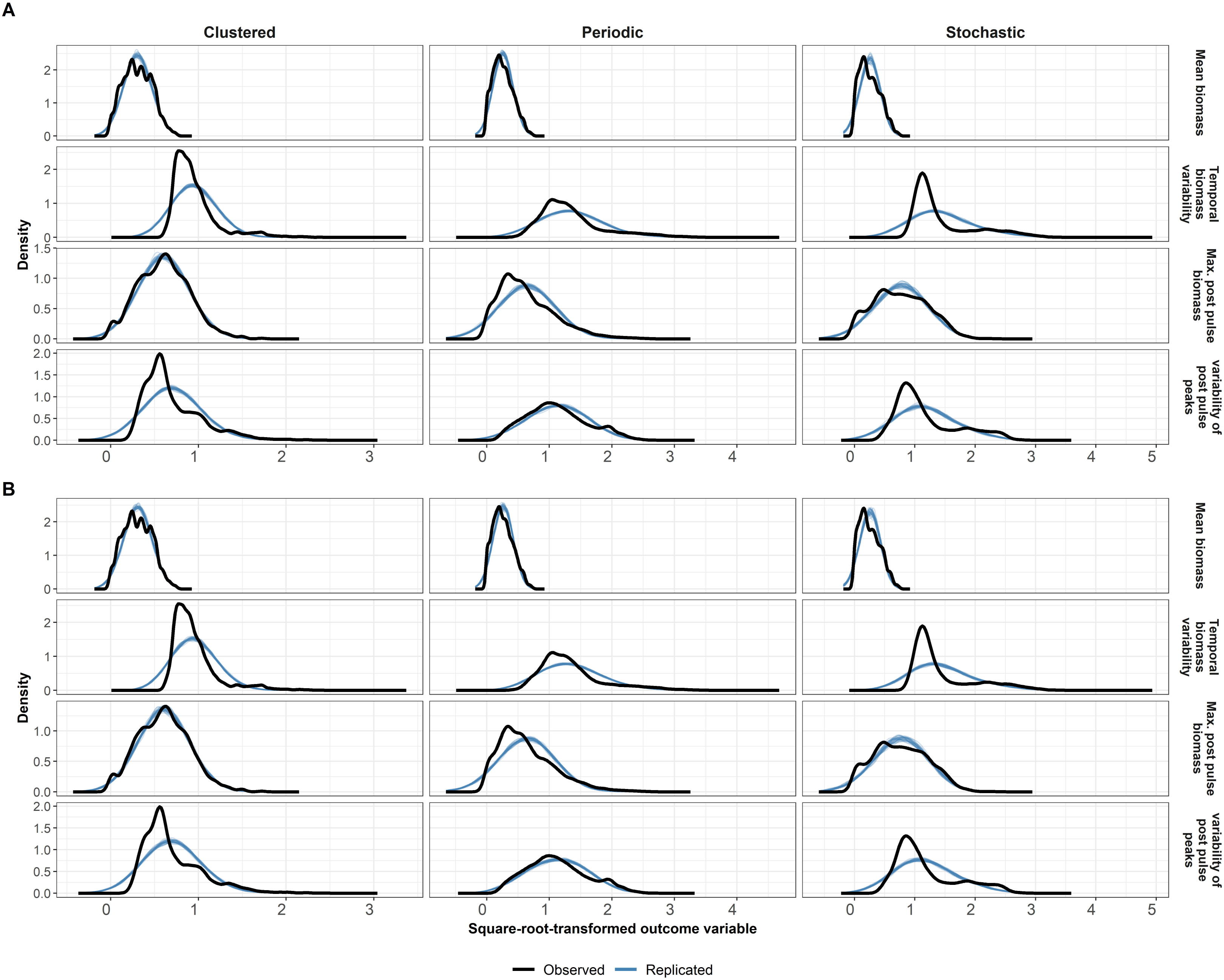
Posterior predictive distributions for the Bayesian models. Observed distributions (black) and posterior predictive distributions (blue) of square-root-transformed bacterial outcomes for models in the (A) bacterial trait and (B) network position groups. Columns show pulse regimes and rows show outcomes. Each blue line represents one of 30 replicated datasets generated from the posterior, pooled across pulse counts. Temporal biomass variability and variability of post-pulse peaks are coefficients of variation. Higher values indicate greater variability.

Network-position associations varied among outcomes and supply regimes **(Figure 4)**. Specialization was generally associated with lower mean biomass and lower maximum post-pulse biomass. Betweenness slopes for mean biomass were negative in the clustered regime and positive in the periodic and stochastic regimes. For maximum post-pulse biomass, betweenness slopes were also more positive at intermediate counts under periodic and stochastic supply, whereas the clustered estimates remained negative. Greater betweenness was associated with higher temporal biomass CV in the clustered and periodic regimes. Eigenvector-centrality slopes were generally small for biomass outcomes, but tended to be negative for temporal biomass CV under periodic supply. Specialization was positively associated with variability among post-pulse peaks in the clustered regime, with less consistent patterns elsewhere. These descriptions concern the displayed posterior means and intervals. They do not establish differences between pulse-count-specific slopes, and inference remains subject to the diagnostic and model-fit limitations above.

**Figure 4.**
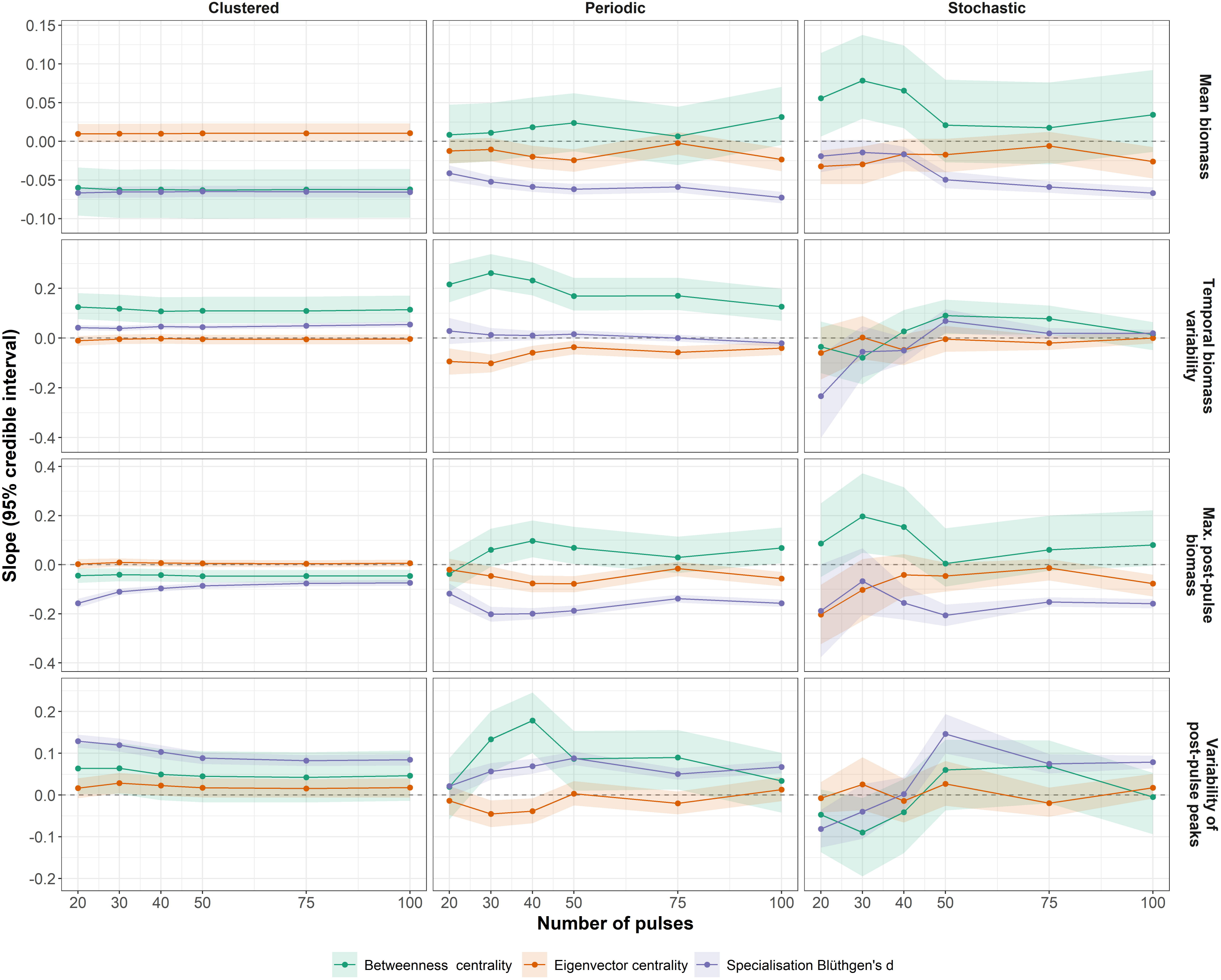
Associations between network position and bacterial outcomes across pulse counts. Posterior mean slopes (points) and 95% credible intervals (shaded bands) for associations between bacterial network properties and outcomes. Columns show resource pulse regimes and rows show square-root-transformed outcomes. Each slope is the change in the transformed outcome per one standard deviation increase in a property, conditional on the other properties in the network position group. The dashed line marks zero. Slopes at different pulse counts are separate parameters; connecting lines aid comparison. Temporal biomass variability and variability of post-pulse peaks are coefficients of variation. Positive slopes indicate greater variability.

Within the metabolic-trait models, posterior mean slopes for total degree were generally positive for mean biomass and maximum post-pulse biomass and negative for variability among post-pulse peaks **(Figure 5)**. Mean consumption strength showed associations in the same directions, generally with smaller slopes on the standardized-predictor scale. Mean production strength showed smaller and less consistent associations. For several low-count stochastic treatments, intervals were wide and included zero. Associations with temporal biomass CV were small or uncertain relative to those for biomass and post-pulse peaks. Thus, traits associated with greater standing biomass and more repeatable peak abundances were not consistently associated with reduced variability throughout the analysis window.

**Figure 5.**
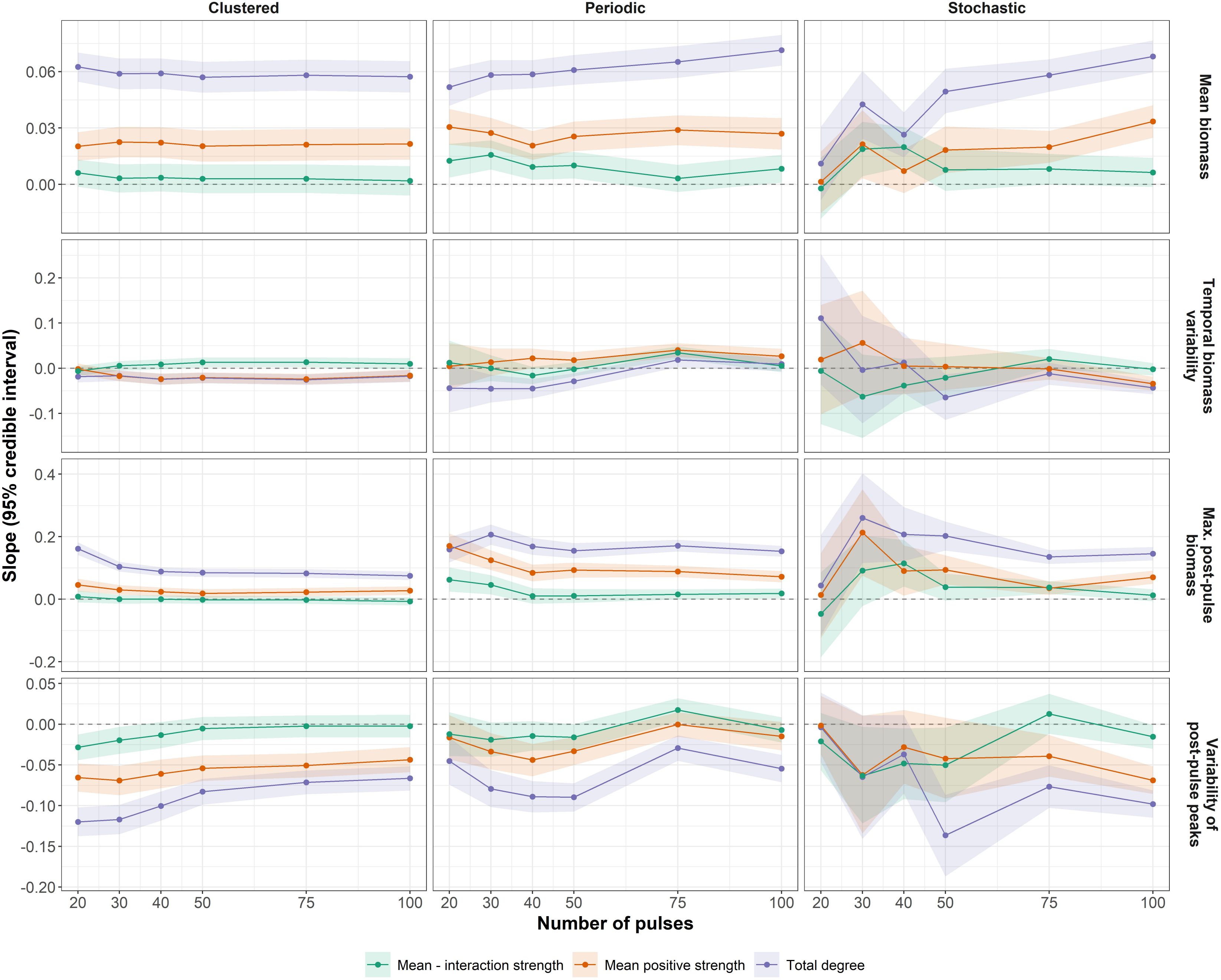
Associations between bacterial traits and outcomes across pulse counts. Posterior mean slopes (points) and 95% credible intervals (shaded bands) for associations between bacterial traits and outcomes. Columns show resource pulse regimes and rows show square-root-transformed outcomes. Each slope is the change in the transformed outcome per one standard deviation increase in a trait, conditional on the other traits in this group. The legend’s mean positive and negative interaction strengths correspond to mean consumption and production strength, respectively. The dashed line marks zero. Slopes at different pulse counts are separate parameters; connecting lines aid comparison. Temporal biomass variability and variability of post-pulse peaks are coefficients of variation. Positive slopes indicate greater variability.

## Discussion

Responses to microbiota-targeted interventions can depend on formulation and dosing (Sniffen et al., 2018), as well as on the ecological properties of the recipient microbiota (Li et al., 2026). We used an *in silico* model to examine how bacterial traits and metabolic network structure shape responses to pulsed resource supply. We simulated three supply regimes across several pulse counts and quantified biomass responses at the bacterial and community levels.

Our simulations indicate that temporal resource supply and metabolic network structure jointly shape microbial community assembly. Representative trajectories suggested greater persistence at higher connectivity and nominal nutrient input, while more frequent pulses reduced relative fluctuations in total biomass. The pulse count associated with the largest biomass depended on the supply regime and connectivity. At the bacterial level, total degree and consumption strength showed more consistent associations with biomass and repeatability of post-pulse peaks than network-position metrics. These results connect community outcomes to the resource-use opportunities available to individual populations. They also suggest why intervention responses may depend on the recipient community as well as the intervention itself (Walter et al., 2018; Li et al., 2026).

Disturbance ecology provides useful hypotheses for interpreting responses to variable supply. The dynamic equilibrium model links diversity to disturbance and productivity through their joint effects on competitive exclusion and population recovery (Huston, 2014). However, our resource-addition pulses differ from the biomass-removal disturbances commonly considered in that framework. Moreover, pulse count changes amplitude and spacing, and the three regimes also differ in decay rate. Consequently, a peak at intermediate pulse counts does not directly test the intermediate disturbance hypothesis. The observed regime-dependent biomass and diversity patterns instead show that the consequences of repeated resource inputs depend on their temporal structure and on the metabolic network through which resources are used. Experiments with controlled dilution also show that the temporal pattern of disturbance can alter the diversity–disturbance relationship (Mancuso et al., 2021), although dilution changes both resource turnover and population loss. In our model, nonlinear uptake offers a plausible route by which fluctuations affect performance (Letten et al., 2018), but coexistence mechanisms were not formally partitioned.

The distinction between network position and metabolic traits helps interpret the bacterial responses. Greater total degree can accompany broader resource access, while greater consumption strength increases potential uptake, consistent with their positive associations with biomass. By comparison, centrality in a sign-agnostic projection only measures shared metabolite associations and does not identify whether those associations are competitive or facilitative. A high-degree bacterium cannot be classified as a keystone species without evidence that its removal has a disproportionate community effect (Amit and Bashan, 2023). Likewise, a lower coefficient of variation of post-pulse peaks indicates more repeatable peak abundances, rather than recovery or resilience. These distinctions are important when translating structural network summaries into ecological mechanisms. Furthermore, a limitation arises from model formulation. Since growth sums uptake across all consumed metabolites without a fixed total uptake budget, bacteria with more links have a higher potential consumption capacity. Thus, increasing connectivity raises community-wide uptake capacity, making the effects of network topology and metabolic capacity partly confounded in our model formulation. Future work could implement a fixed enzyme budget which constrains each bacterium uptake capacity (Posfai et al., 2017).

Alternative stable states offer a useful conceptual framework for microbial interventions (Scheffer et al., 2001; Fujita et al., 2023, 2025) but were not demonstrated here. The underlying interaction matrix was fixed, and **Figure 2** compares surviving subnetworks under different forcing schedules. Establishing alternative attractors would require replicated initial conditions under identical forcing, convergence or persistence criteria, and tests of recovery or hysteresis. Resource timing may nevertheless affect community membership during assembly, complementing evidence that pulsed and continuous resource supply can yield different microbial outcomes (Letten and Ludington, 2023). This provides a testable ecological rationale for considering resource-delivery schedules alongside resource composition in future experiments. Ecological frameworks can inform dietary, prebiotic or probiotic interventions (Lemon et al., 2012), but applications of the present results remain hypotheses because the model includes no host, spatial structure or explicit intervention trial.

Several limitations constrain interpretation. The model uses randomly sampled metabolic coefficients and does not explicitly enforce stoichiometric or energetic balance between uptake and secretion. Parameter values define a stylized system, and sensitivity to those choices remains to be established. Comparisons among regimes combine changes in timing and pulse duration, while the nominal input scaling need not equalize realized supply within the finite simulation or the post-transient analysis window. Peak-based outcomes also use different observation windows among regimes and may include overlapping responses. Finally, regression results are conditional on bacterial persistence and persistence itself proved sensitive to the solver step size in the periodic and stochastic regimes, because communities passed through very low densities during the initial resource-poor phase. Results that depend on persistence therefore warrant particular caution. The network-level random intercept accounts for shared network identity, and repeated observations of a bacterium across treatments may retain additional dependence. Several models showed sampling warnings, and some posterior predictive distributions missed secondary modes. The simulated populations were continuously active, and dormancy can alter coexistence under fluctuating resources (Letten et al., 2024).

## Conclusion

Resource timing and metabolic network structure jointly shape persistence, standing biomass and temporal variability in this model. Consumption-related traits provide more consistent associations with bacterial biomass and repeatability of post-pulse peaks than network position alone. The key implication is that resource-delivery schedules and microbial resource-use traits should be considered together when formulating and testing hypotheses about community assembly. Applying these findings to microbiota-targeted interventions will require experimental validation and resolution of the numerical and statistical limitations.

## Data availability statement

The code repository for this study is: https://github.com/JackJansma/Metabolic-network-structure-shapes-microbial-responses-to-temporal-variability-of-resource-influx. It is intended to provide the R scripts for the bacteria–metabolite simulations, community and bacterial outcome calculations, network analyses, Bayesian models and figure generation, together with dependency information.

## Author contributions

J.J., P.L. and C.H. conceived and designed the study (Conceptualization, Methodology). J.J. performed the simulations and analyzed the data (Software, Formal analysis). J.J. drafted the manuscript (Writing – original draft). All authors reviewed and edited the manuscript (Writing – review and editing) and approved the final version.

## Acknowledgements

The authors have no acknowledgements to declare.

Values used in all simulations unless stated otherwise. Indices denote metabolites (*i* = 1, …, 100) and bacteria (*j* = 1, …, 100). Parameters given as distributions were sampled as follows: half-saturation constants, *K*_*i,j*_, were drawn once and shared across all simulations; interaction coefficients, *c*_*i,j*_, were drawn independently for each network realization, with each entry non-zero with probability equal to the connectivity level (0.15, 0.20, 0.25 or 0.30) and non-zero values were drawn from Normal(0,0.1); initial conditions were drawn as ten sets, each applied to every network. LogNormal parameters are given on the log scale (median *K*_*i,j*_ = 0.001). Time is in arbitrary simulation units; metabolite concentrations are in arbitrary units (a.u.). The outflow rate λ applies to both metabolites and bacteria. Experimental design factors (connectivity, supply regime, pulse number, resource input and decay rates) are listed in the methods section.

Community outcomes were calculated after excluding the transient phase (*t* < 500). The coefficient of variation (CV), calculated as standard deviation (SD) divided by mean biomass, measures relative temporal variability; smaller values indicate greater temporal constancy. The area under the curve (AUC) measures standing biomass integrated over time by the trapezoidal rule. For Shannon diversity, each bacterium’s relative biomass was its share of the total biomass of bacteria satisfying *B*_*j*_(*t*) > 10^−6^, where *B*_*present*_ (*t*) is the set of bacteria present at time (*t*). Shannon diversity requires at least one bacterium above the threshold. The biomass CV requires a positive mean biomass.

Properties were calculated from the interaction matrix **C** or the undirected bacterial projection **P**. The link between metabolite *i* and bacterium *j* is described by *c*_*i,j*_. Consumptive and productive links are counted as *N*^+^ and *N*^-^, respectively. Metabolite overlap for a bacterium 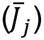 is its mean pairwise Jaccard similarity across the other *B* - 1 bacteria. Here, *J*_*j,l*_ is the similarity between bacteria *j* and *l*, and *M*_*j*_ and *M*_*l*_ are the sets of metabolites linked to bacteria *j* and *l*, respectively. Positive and negative coefficients denote consumption and production, respectively, rather than beneficial and harmful effects on other bacteria. Metrics were computed in igraph with default arguments, except where stated. Bacterial specialization was quantified with a d-type index (Blüthgen et al., 2006), implemented directly in R. We used the positive (consumption) part of the interaction matrix 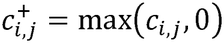, with continuous coefficient values as weights; production coefficients were excluded. For each bacterium *j*, the uptake profile 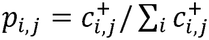 was compared with the network-level consumption profile 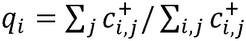 using the Kullback–Leibler divergence, 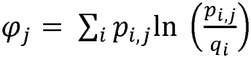, divided by ln |*M*| (|*M*| = 100). Because the coefficients are continuous, we did not compute the standardized index *d*′ whose minimum and maximum are defined for integer interaction counts. The reference distribution *q*_*i*_ reflects how strongly each metabolite is consumed across the community, not external supply. Bacteria without positive coefficients were assigned *φ*_*j*_ = 0.

Bacterial outcomes were calculated for species *j* with *B*_*j*_ > 10^−6^ in more than 5% of recorded post-transient observations (after excluding *t* < 500). Only pulses with onset in the post-transient period were used, forming the set *P*. Pulses before the post-transient period were excluded even if their effects extended into the post-transient phase. For each pulse *p*, the post-pulse peak is the maximum abundance within the regime-specific window *W*_*r*_: 25, 5 and 10 recorded output points for the clustered, periodic and stochastic regimes *r*, respectively. A window is truncated at the last output point before the next pulse, so windows never overlap. It is also truncated at the end of the simulation. The maximum post-pulse biomass is the largest of these peaks. The CV of peaks across pulses measures response variability, with smaller values indicating more repeatable peak abundances. Peak metrics use absolute post-pulse biomass, without subtracting the pre-pulse baseline.

