## Supplementary figure 3 for "Metabolic network structure shapes microbial responses to pulsed resources"

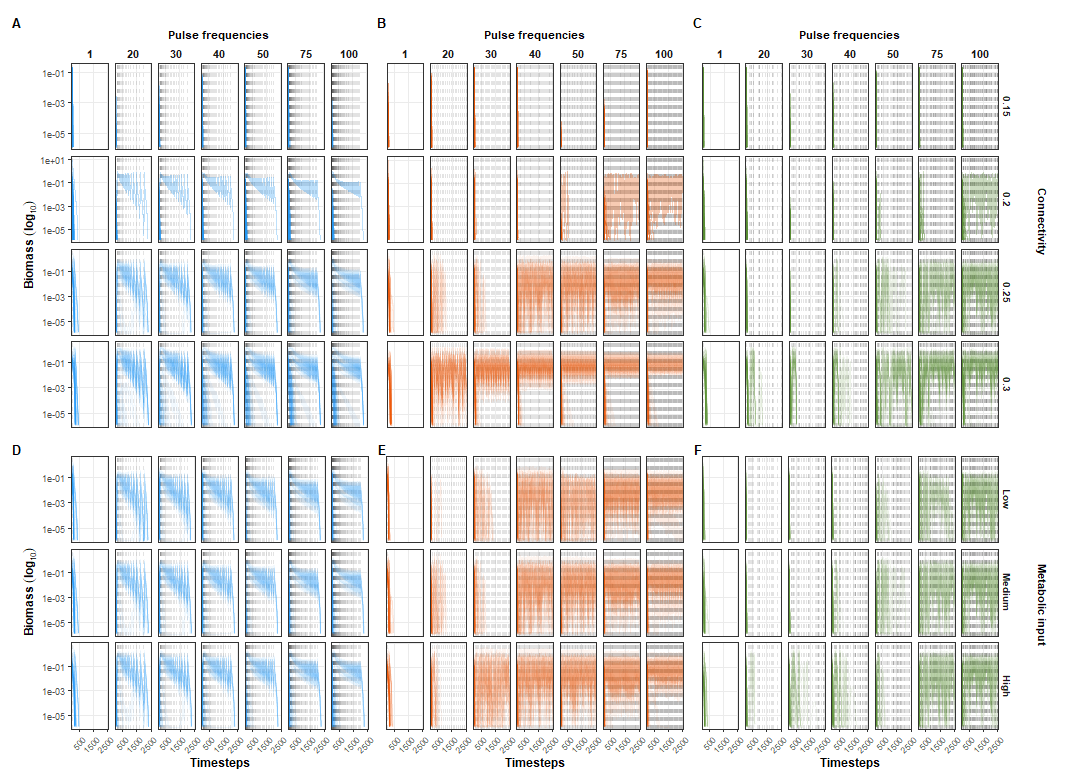

**Supplementary Figure 3. Bacterial biomass trajectories across connectivity and resource input levels**

Representative trajectories from one generated network and one set of initial conditions per regime. Each colored line shows the biomass of one bacterial population on a log₁₀ scale; vertical grey lines mark resource pulses. Panels (A–C) compare network connectivity under clustered, periodic and stochastic supply, respectively, at nominal resource input 30. Panels (D–F) compare nominal resource inputs of 10 (low), 30 (medium) and 60 (high) under the same three regimes at connectivity C = 0.25. Columns show pulse counts. These examples illustrate persistence in individual realizations.
