## Supplementary figures 1 and 2 for "Metabolic network structure shapes microbial responses to pulsed resources"

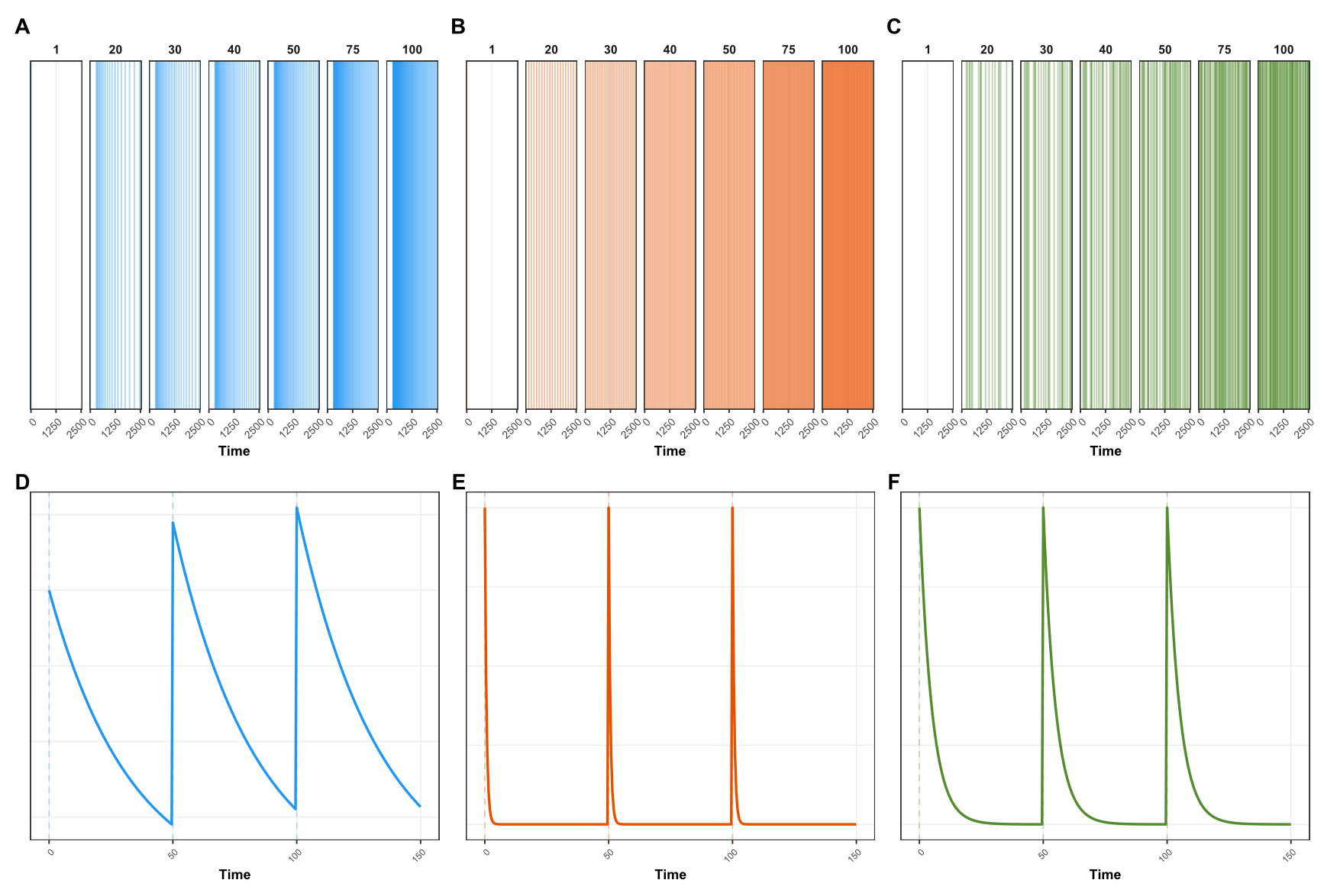

**Supplementary Figure 1. Resource pulse schedules and supply profiles**

Resource supply regimes differed in pulse timing, decay rate and pulse count (1, 20, 30, 40, 50, 75 or 100 pulses). Panels show pulse timing under (A) clustered, (B) periodic and (C) stochastic supply. Clustered pulse times followed the exponential spacing function described in the Materials and methods, with the first pulse at t = 0 and subsequent pulses beginning at t = 300. Periodic pulses were equally spaced, whereas stochastic intervals were drawn from a gamma distribution with shape 2 and rescaled to the simulation interval. Panels (D–F) illustrate the clustered, periodic and stochastic decay rates, respectively. Each panel shows example pulses at t = 0, 50 and 100. The corresponding decay rates were $\delta$ = 0.03, 1.5 and 0.20 time⁻¹. These curves show only the external supply rate.

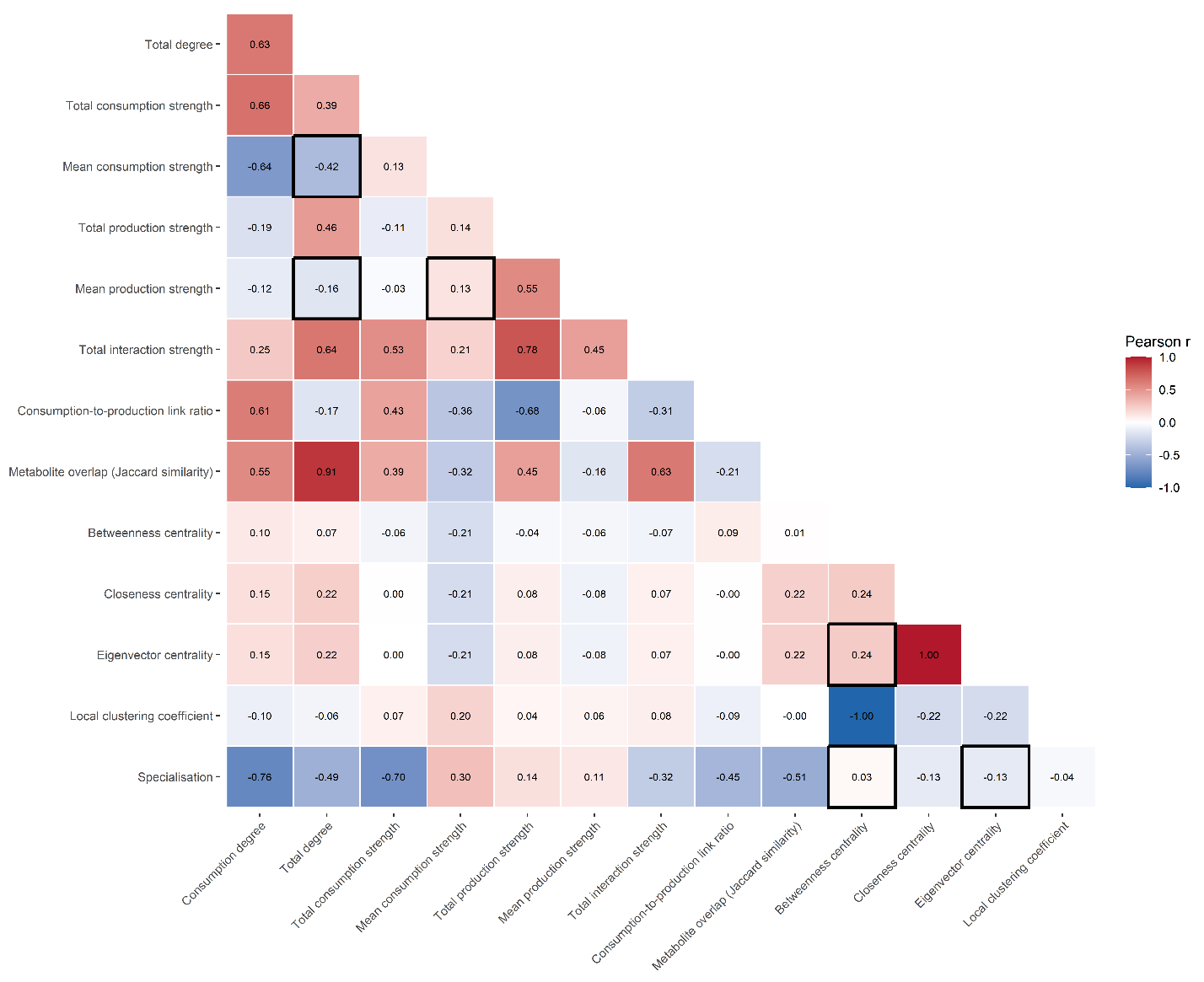

**Supplementary Figure 2. Pairwise correlations among bacterial properties**

Pearson correlation coefficients among candidate bacterial predictors for simulations with network connectivity C = 0.25, nominal resource input 60 and 50 pulses. Cell values and colors show Pearson’s r. Black boxes mark pairwise correlations within each of the two predictor groups used in the Bayesian models.
