## Supplementary figures 4-8 for "Metabolic network structure shapes microbial responses to pulsed resources"

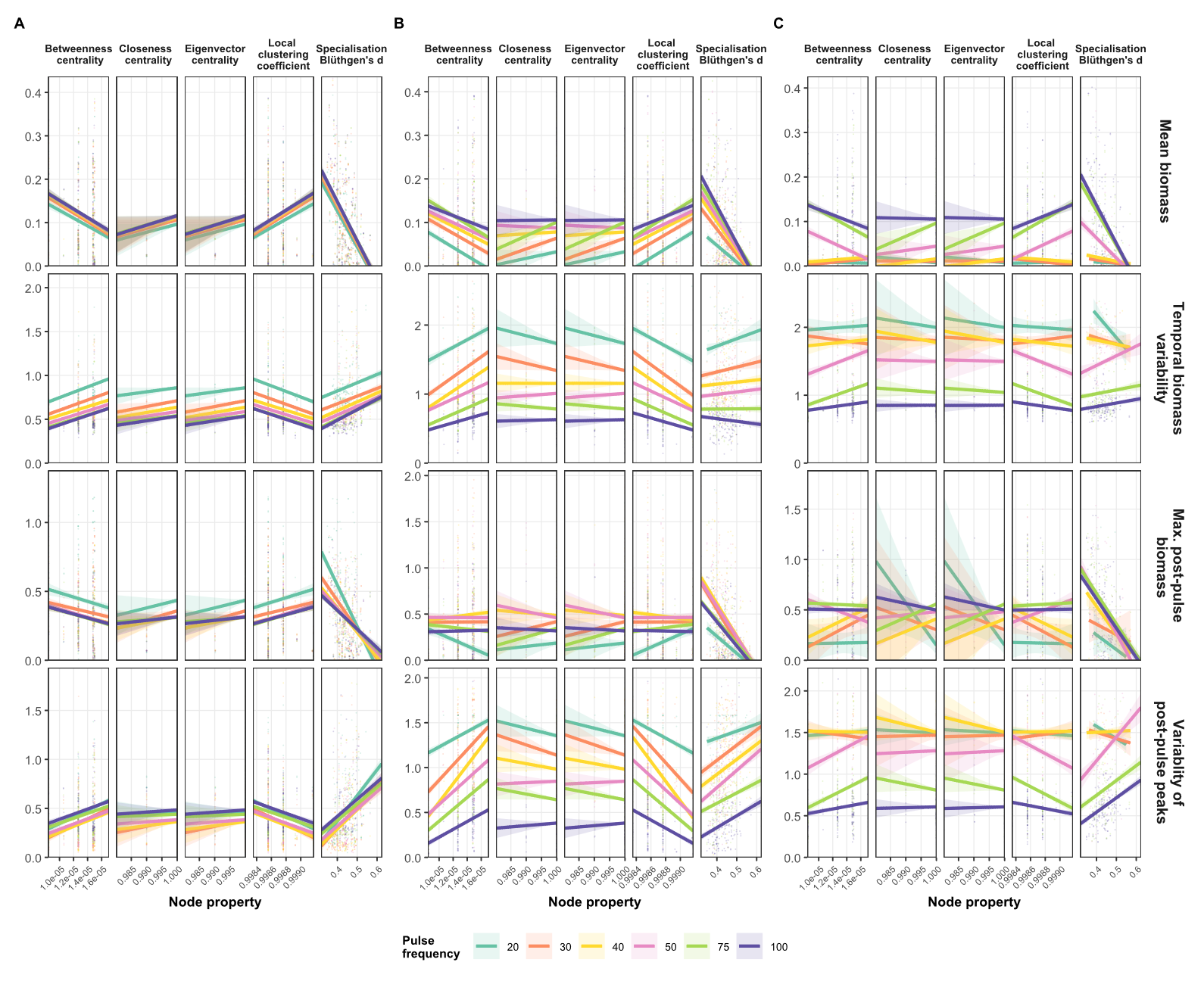
**Supplementary Figure 4. Associations between network position and bacterial outcomes**

Relationships between bacterial network properties **(Table 3)** and outcomes **(Table 4)** under (A) clustered, (B) periodic and (C) stochastic resource supply. Outcomes are shown as ln(1 + y), where y is the untransformed outcome. Colors indicate pulse counts. Each point represents a bacterial population above the biomass threshold of 10⁻⁶ at more than 5% of sampled times in the post-transient phase (t ≥ 500). A random 10% subset is plotted to improve clarity; linear fits use the complete dataset. Shaded bands show 95% confidence intervals for the fitted means. All simulations used nominal resource input 60 and network connectivity C = 0.25. Temporal biomass variability and variability of post-pulse peaks are coefficients of variation. Lower values indicate greater temporal constancy and more consistent peak biomass, respectively. The fitted lines show unadjusted descriptive associations.

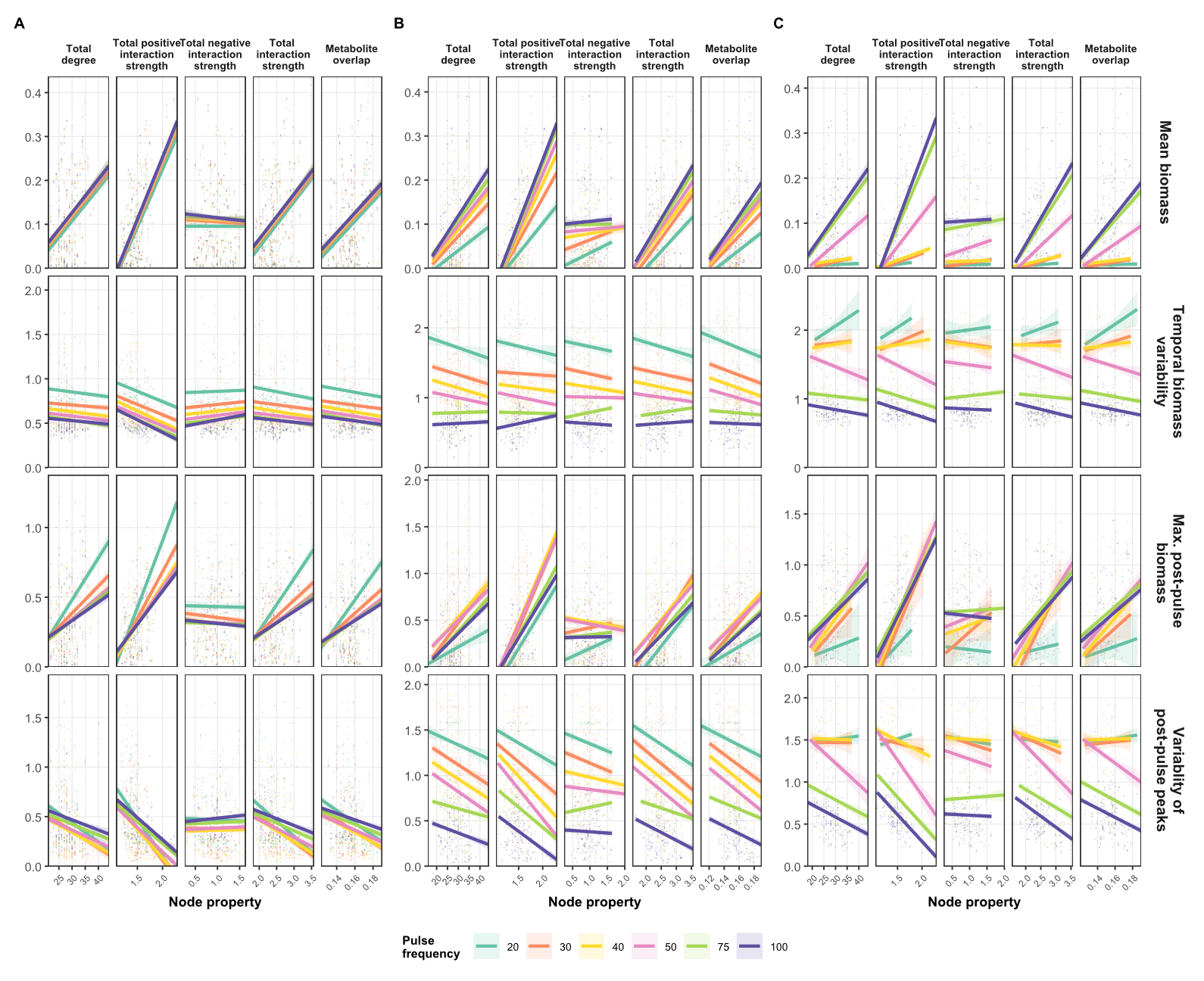

**Supplementary Figure 5. Associations between bacterial metabolic properties and bacterial outcomes**

Relationships between bacterial metabolic properties **(Table 3)** and outcomes **(Table 4)** under (A) clustered, (B) periodic and (C) stochastic resource supply. Outcomes are shown as ln(1 + y), where y is the untransformed outcome. Colors indicate pulse counts. Each point represents a bacterial population above the biomass threshold of 10⁻⁶ at more than 5% of sampled times in the post-transient phase (t ≥ 500). A random 10% subset is plotted to improve clarity; linear fits use the complete dataset. Shaded bands show 95% confidence intervals for the fitted means. All simulations used nominal resource input 60 and network connectivity C = 0.25. Temporal biomass variability and variability of post-pulse peaks are coefficients of variation. Lower values indicate greater temporal constancy and more consistent peak biomass, respectively. The fitted lines show unadjusted descriptive associations.

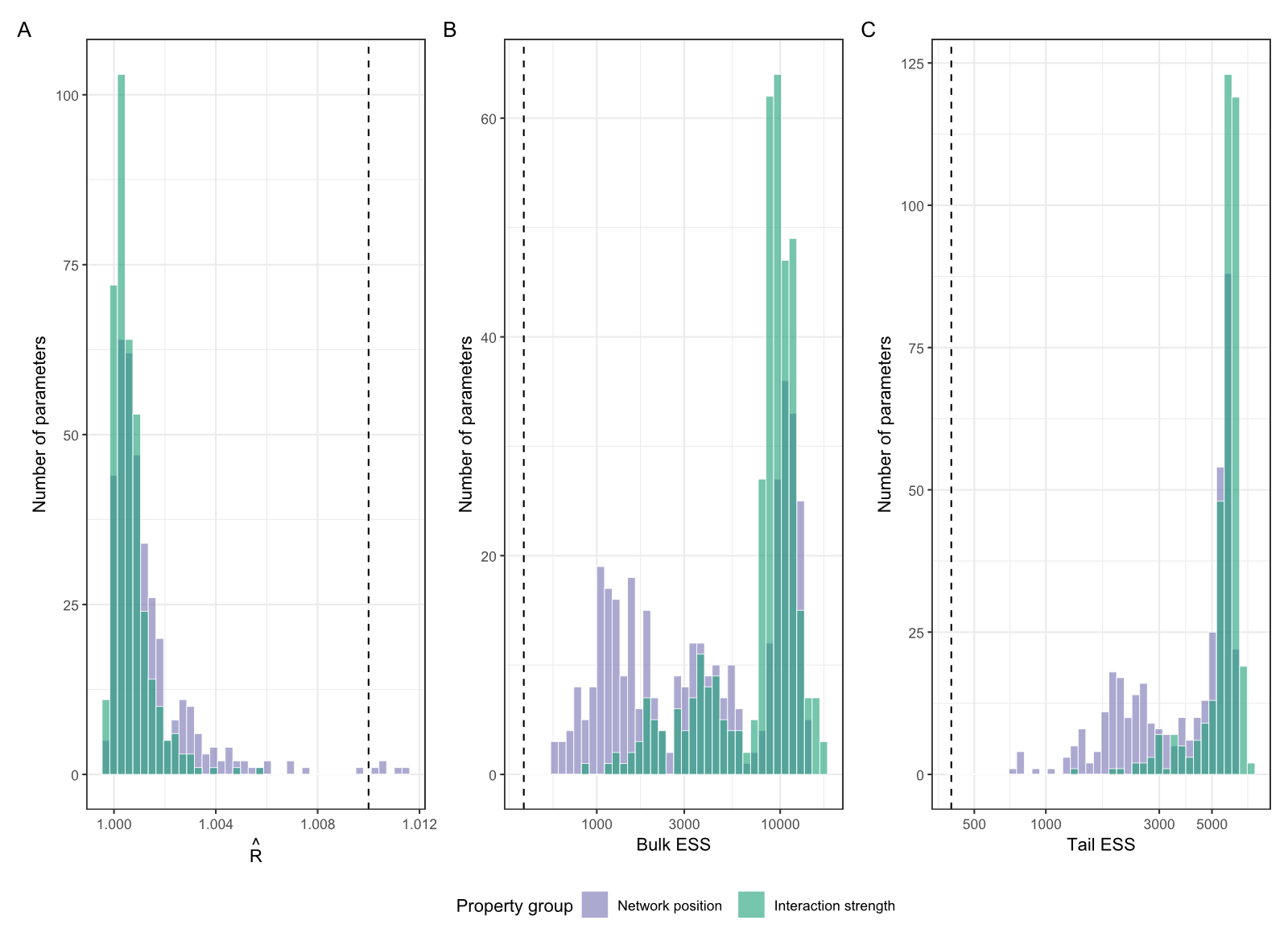
**Supplementary Figure 6. Bayesian model convergence diagnostics**

Distributions of (A) R-hat, (B) bulk effective sample size (ESS) and (C) tail ESS for population-level and variance parameters across all 24 Bayesian models, colored by predictor group. The legend’s “Interaction strength” group corresponds to the bacterial trait models. Dashed lines mark the reference thresholds R-hat = 1.01 and ESS = 400. Each model was fitted using four chains of 4,000 iterations, including 2,000 warm-up iterations per chain. These diagnostics complement the divergent-transition counts reported in the Results.

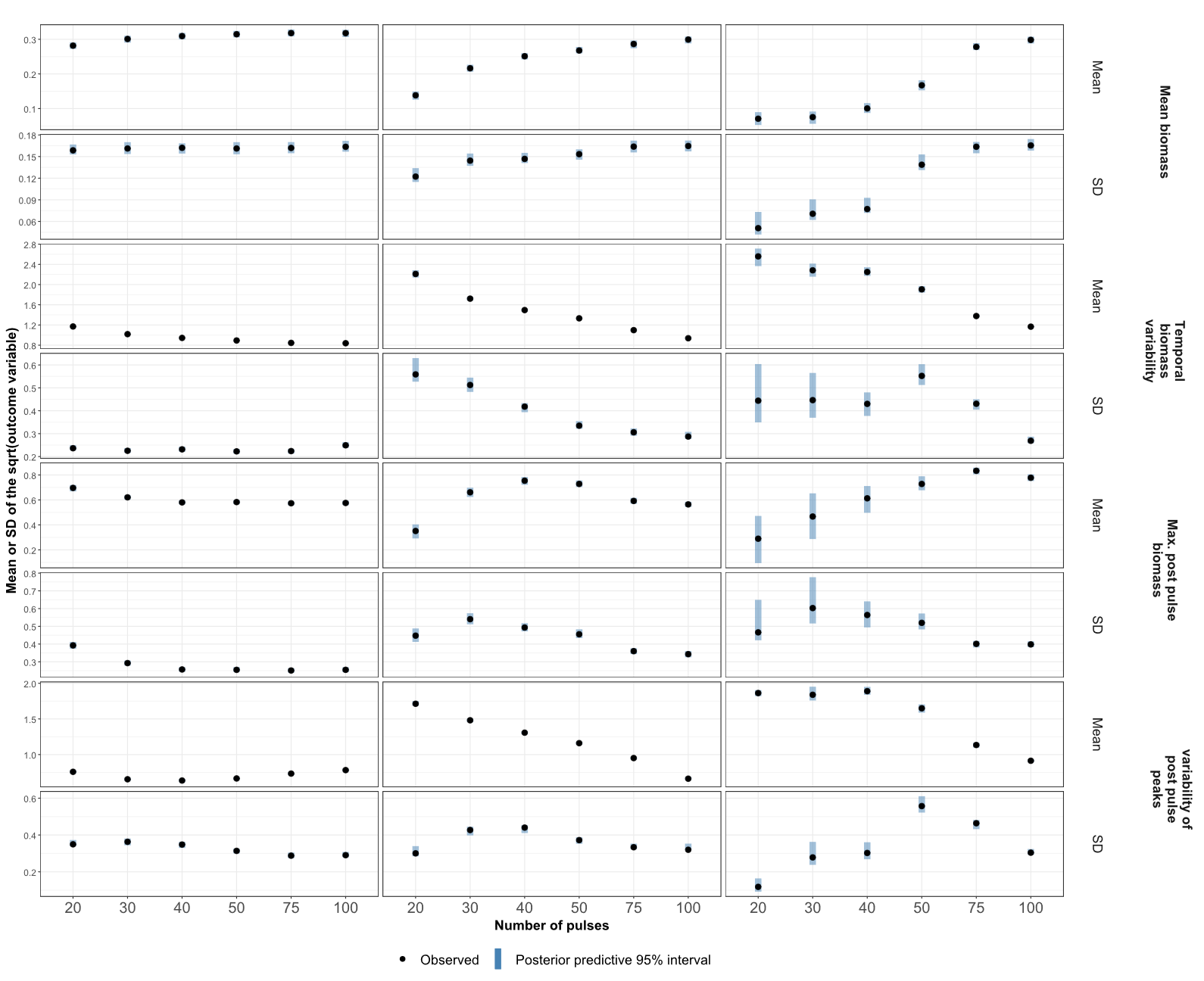

**Supplementary Figure 7. Posterior predictive checks for models of network position**

Observed statistics (black points) and 95% posterior predictive intervals (blue bars) for the mean and standard deviation (SD) of square-root-transformed outcomes at each pulse count. Columns show clustered, periodic and stochastic supply from left to right. Models included betweenness centrality, eigenvector centrality and specialization in the network position group. Each interval summarizes the corresponding statistic across 200 replicated datasets drawn from the posterior. Temporal biomass variability and variability of post-pulse peaks are coefficients of variation. Higher values indicate greater variability.

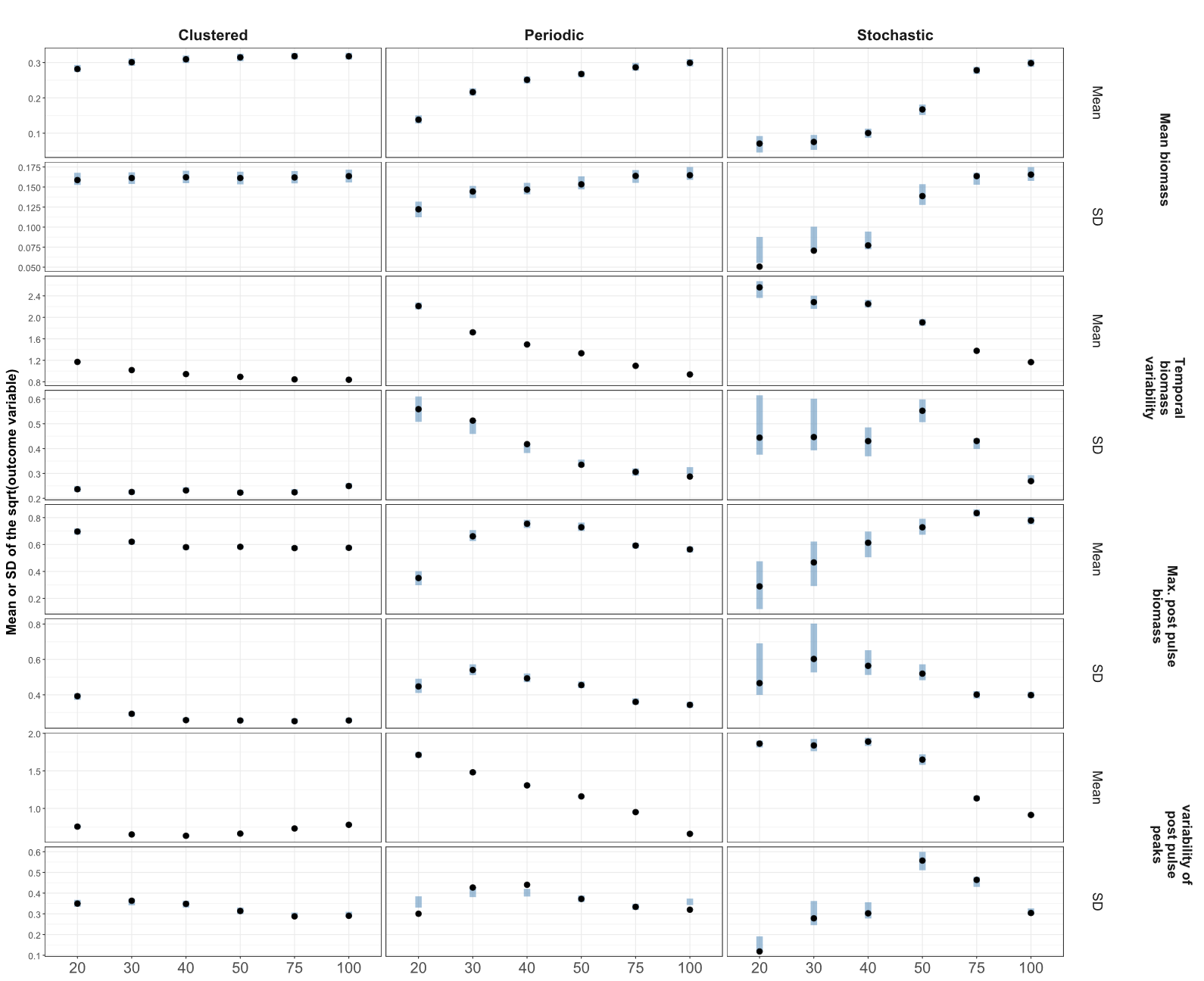

**Supplementary Figure 8. Posterior predictive checks for models of bacterial traits**

Observed statistics (black points) and 95% posterior predictive intervals (blue bars) for the mean and standard deviation (SD) of square-root-transformed outcomes at each pulse count. Models included total degree, mean consumption strength and mean production strength in the bacterial trait group. Each interval summarizes the corresponding statistic across 200 replicated datasets drawn from the posterior. Temporal biomass variability and variability of post-pulse peaks are coefficients of variation. Higher values indicate greater variability.
